# Targeted proteomics and chemical barcoding enable *in vivo* pharmacokinetic measurement of designed miniproteins

**DOI:** 10.64898/2026.12.23.776444

**Authors:** Valerie N. Lynch, Veronika A. Glukhova, Xavier Michelet, Arturo Vera Rodriguez, Daniel J. Echelman, María E. Ilases, James W. Bowman, Justin A. Peruzzi, Edson N. Cárcamo Noriega, Christopher D. McGann, Christopher D. Bahl, Devin K. Schweppe

## Abstract

Small, computationally-designed proteins represent a new therapeutic modality for a wide range of human diseases. Owing to the computational design process, these ‘miniprotein’ sequences are often changed rapidly throughout development, meaning that implementation of canonical internal standard-guided methods for quantitation of those proteins fail to scale. To overcome this challenge, we sought to enable quantitative measurement of designed miniproteins in primary mammalian tissues with a cost-effective and flexible pipeline. We established this pipeline using an optimized ion mobility scheme and parallel reaction monitoring coupled with chemical barcoding to obviate the synthesis of heavy-isotope-labelled internal standards. We show that targeted quantitative measurements of designed miniproteins can be readily implemented for pharmacokinetic measurements in murine brain, spleen, liver, and plasma. Targeted miniprotein assays produced robust and consistent measurements across technical and biological replicates and increased sensitivity compared to canonical immunoassays.

## Introduction

Computationally designed miniproteins, or minibinders, are a new class of biologics that have emerged as a powerful therapeutic modality^1–3^. These small molecular weight (1-10 kDa) proteins are highly stable while maintaining the potency and specificity advantages of large proteins^2,4^. Computational design of these proteins has been enabled by rapid development of protein structure prediction software^5^ and deep learning-assisted design methods^6^. These computational tools enable high-throughput development of protein ligands with new focus on therapeutic opportunities.

The therapeutic potential of miniproteins has been demonstrated across diverse applications, from antiviral agents to cancer therapeutics. Miniproteins can be designed to bind clinically relevant targets, including viral virulence factors^3^, with picomolar and sub-picomolar affinities. Importantly these miniproteins were highly thermostable,^7^ resistant to proteolysis,^8^ produced low immunogenicity,^9^ and were significantly smaller than antibodies targeting the same proteins. Moreover, modern miniprotein design programs can generate thousands of unique design candidates, offering immense flexibility but also technical challenges for analytical measurements^10^.

Miniproteins are inherently compatible with common proteomics pipelines such as heat denaturation and protease treatments^2,10^, but present unique analytical challenges, particularly for pharmacokinetic (PK) studies. For example, while miniproteins often have high affinities, they can be quickly cleared from the blood^2^. Standard measurement of biologics in pharmacokinetic studies commonly use enzyme-linked immunosorbent assays (ELISA)^11^. However, immunoassays such as ELISAs rely on antibodies, which can suffer from cross-reactivity, batch variability, and native or artifactual interferences that can drive discordant measurements^12–14^. Moreover, development of sequence-specific antibodies for identification of each individual miniprotein candidate would be cost and time prohibitive.

We reasoned that a targeted, mass-spectrometry-based proteomics workflow would provide a scalable alternative approach for miniprotein screening and pharmacokinetic analyses. In particular, parallel reaction monitoring (PRM) enables selective, sensitive, and high-throughput quantification of proteins down to attomole limits of detection and quantification^15^. Moreover, we could take advantage of targeted proteomics methods that are species-agnostic and can target essentially any peptide or protein sequence, including modified forms of proteins^16,17,18^. PRM also has improved linear response in the analyses of standard curves compared to other targeted methods such as selected ion monitoring or selected reaction monitoring^19^. The integration of stable isotope-labeled internal standards (IS-PRM) enables detection and absolute quantification of peptides at low attomole levels^17,20–22^. Rather than using peptide synthesis, internal standard peptides can also be derived directly from recombinant proteins^23,24^.

Here, we implemented a targeted, multiplexed PRM-based assay to quantify miniproteins in biological samples. We optimized peptide selection and analytical parameters to maximize peptide detection sensitivity. Using miniproteins to generate internal standard peptides enables fast and flexible design of proteins without the need to synthesize peptides for every possible miniprotein design. Rather than integrate heavy isotopes directly into the miniprotein peptides, we used chemical barcodes (TMTpro) to enable IS-PRM quantification. We then used our IS-PRM assay to monitor miniprotein abundance in the serum of treated mice for 96 hours. Miniprotein IS-PRM assay measurements were consistent with matched ELISA measurements, and, while ELISAs were unable to detect miniprotein at 96 hours, IS-PRM enabled detection of miniprotein in serum across the entire time course.

### Experimental Procedures Miniprotein information

The miniprotein selected for this work is a dual specificity binder of TNFR1 and albumin. The sequence of the miniprotein is:

SGSARDYLERLRDEGRISGVLKQQLIDLLDRGEYEQAVIDYANDYIESEGGSSARDYLERLRDEGRISGVLKQQLIDLLDRGEYEQAVIDYANDYIESEGGSLEEAIEEAIERLREAGITSEYFFRLIEKGKTVEGVRALTEEILKSGS

### Miniprotein production and purification

Miniproteins were expressed in *Escherichia coli* Lemo21(DE3) and purified by immobilized metal affinity chromatography (IMAC) following Cárcamo et al,^25^ with the following modifications. Cultures were scaled from 2 mL to 100 mL in 500 mL flasks incubated at 250 rpm; all other culture conditions were as previously described. Clarified lysate was loaded onto 5 mL of agarose Ni-NTA resin in a gravity column, and all washes were scaled to the resin volume. The miniprotein was eluted in 20 mL by protease elution with AIProtease (0.02 mg/mL) incubation overnight at room temperature with mixing by rolling in a 50 mL conical tube. To remove endotoxin, the eluate was further purified by reverse-phase HPLC using a Shim-pack GIST C18 column (5 µm, 10 × 250 mm; Shimadzu) using a step gradient of 25% B for 20 min, 50% B for 20 min, and 100% B for 20 min, where buffer A was 0.1% (v/v) trifluoroacetic acid (TFA) in ultrapure water, and buffer B was acetonitrile supplemented with 0.1% (v/v) TFA. The flow rate was 2.8 mL/min, the column was kept at 30°C, and elution was monitored via absorption at 230 nm. Fractions containing the miniprotein were pooled, lyophilized, and resuspended in 150 mM phosphate, 137 mM NaCl, pH 7.4. Purity was assessed by SDS-PAGE (**Figure S1**). Endotoxin was measured with an Endosafe cartridge (range 0.05–5 EU/mL) with protein diluted to 0.1 mg/mL in ultrapure water; endotoxin measurements were below the limit of detection.

### Internal Standard miniprotein sample preparation

An aliquot of purified miniprotein at 10 pmol/μL was reduced with 5 mM dithiothreitol (DTT) for 30 minutes at room temperature and alkylated with 20 mM iodoacetamide (IAA) for 1 hour in the dark at room temperature. The IAA reaction was quenched with 15 mM of DTT for 30 minutes at room temperature. Single-pot solid-phase sample preparation (SP3)^26^ using Sera-Mag SpeedBeads was used to desalt samples. After the final SP3 wash, beads were resuspended in 20 μL of 200 mM EPPS and an on-bead protein digestion was performed by adding LysC at a 1:50 ratio (protease:protein) overnight (16-24 hours) on a thermomixer at room temperature, followed by adding trypsin at a 1:50 ratio for 6 hours at 37°C at 1050 rpm. The reaction was stopped by addition of 100 μL of 2% formic acid, 5% acetonitrile to the sample to bring the pH to less than 3. The sample was then desalted using a C18 STAGE tip^27^. Samples were dried down completely and resuspended in 25 μL of 2% formic acid, 5% acetonitrile (1 pmol/μL final).

### Parallel reaction monitoring LC-MS/MS methods

Samples were analyzed on an Orbitrap Eclipse Tribrid Mass Spectrometer (Thermo Fisher Scientific) in-line with an Easy-nLC 1200 UHPLC (Thermo Fisher Scientific). The peptides underwent separation using a 15 cm-long C18 column with a 75 μm inner diameter, with a particle size of 1.7 μm (IonOpticks). The MS1 resolution was set to 120,000 with a scan range of 400-2000 m/z, a normalized automatic gain control (AGC) target of 200%, and a maximum injection time of 50 ms. The FAIMS voltage was cycled between activated at compensation voltages (CV) of −40 V, −60, and −80 V. MS2 scans were collected in the ion trap^28^ with an AGC target of 200%, maximum injection time of 50 ms, isolation window of 0.5 m/z, CID collision energy of 35% (10ms activation time), and “Rapid” scan rate.

A dilution series of the purified miniprotein was created with a range of 500 amol to 500 fmol (500 amol, 1 fmol, 5 fmol, 10 fmol, 25 fmol, 50 fmol, 100 fmol, 125 fmol, 250 fmol, 500 fmol) to determine lower limits of detection and candidate peptides for the PRM assay. For analysis, 1 μL, 2 μL, or 4 μL of purified samples were injected on-column depending on the concentration.

To optimize the compensation voltage (CV) for the application of Field Asymmetric Ion Mobility Spectrometry (FAIMS)^29^, two CV sweeps were performed with a range of −35V to −60V and −60 to −85 in increments of 5 CV respectively. For these runs, 100 fmol of pure miniprotein was injected to determine the optimal CV for its quantification. The optimal CV was determined based on the maximal intensity of miniprotein peptides using Skyline^30^.

### Mouse pharmacokinetic treatment

Three wildtype male C57BL/6 mice were administered 100 μl of miniprotein diluted in PBS at a dose of 210.75 mg/kg by intravenous tail vein injection once. Plasma (~20-50 μL) was collected via submandibular bleed at 5 minutes, 1 hour, 6 hours, 24 hours and 96 hours after miniprotein injection, collected in K3 EDTA tubes, and preserved at −80°C.

### Plasma sample preparation for mass spectrometry

Five μL of mouse pharmacokinetic (PK) plasma samples was added to 75 μL of cell lysis buffer (8M Urea, 50 mM EPPS, 50 mM NaCl) for a 16x dilution for each sample. Each PK sample was centrifuged at 21,130×g at 4°C for 30 minutes. After centrifugation, 70 μL of the supernatant was aspirated and placed in a clean 1.5 mL microcentrifuge tube. A BCA assay (Pierce) was performed to determine the protein concentration for each PK sample. Cleared lysate containing 25 μg of protein material for each PK sample were placed into separate wells of a 1.1 mL 96 well plate and HPLC water was added to bring the volume of the sample to 25 μL for each sample for final concentration of 1 ug/uL. PK samples were reduced and alkylated with 25 mM DTT (5 mM final) for 30 minutes at room temperature and 100 mM IAA (20 mM final) for 1 hour in the dark at room temperature. The IAA reaction was then quenched with 100 mM DTT (15 mM final) for 30 minutes at room temperature.

To desalt the samples after reduction and alkylation, single-pot solid phase sample preparation (SP3)^26^ using Sera-Mag SpeedBeads was performed within the 1.1 mL 96 well plate. After the final wash, beads were resuspended in 20 μL of 200 mM EPPS and an on-bead protein digestion was performed by adding LysC at a 1:50 ratio (protease:protein) overnight (16-24 hours) on a thermomixer at room temperature then adding trypsin at a 1:50 ratio for 6 hours at 37°C at 1050 rpm. TMTpro 18-plex was used to label each PK sample at a 2.5:1 ratio of TMTpro reagents to peptide^31^. Samples were labeled at room temperature for 1 hour and remaining TMTpro was quenched with 3 μL of 5% hydroxylamine (0.3% final) for 15 minutes at room temperature. The 1.1 mL 96 well plate was placed on a magnetic stand to let SP3 beads aggregate and supernatant for each sample was transferred into an identical well of a new 1.1 mL 96 well plate. To adjust the pH to less than 3, 100 μL of 2% formic acid, 5% acetonitrile was added to each well. Samples were desalted using an Oasis HLB 96-well μElution Plate (Waters) and eluates were collected in a new 1.1 mL 96-well plate containing 0.5 mL PCR tubes in wells that the desalted sample eluted into. A vacuum manifold set at −300 mmHg was used to elute samples through the μElution plate. After elution, samples were dried and resuspended in 2% formic acid, 5% acetonitrile for a final concentration of 1 μg/μL for each PK sample. Once the PK samples and miniprotein internal standard were prepared, 9 μL of PK sample and 1 μL of miniprotein internal standard were mixed, diluting the internal standard peptides to 100 fmol/μl.

### Data analysis for mass spectrometry

Samples were processed using Skyline daily^30^. Transitions for miniproteins were calculated based on tryptic peptides with TMTpro static modifications on lysines and peptide N-termini. The limit of detection and quantification work was based on previous studies^32^. Data and Skyline files are available through Panorama^33^:

https://panoramaweb.org/UW%20-%20Schweppe%20Lab/Miniprotein%20Paper%20data/project-begin.view

### Plasma sample preparation for ELISA

Five μL of mouse pharmacokinetic (PK) plasma samples was added to 75 μL of lysis buffer (8 M Urea, 50 mM EPPS, 50 mM NaCl) for a 16x dilution for each sample. Each PK sample was centrifuged at 21,130×g at 4°C for 30 minutes. After centrifugation, 70 μL of the supernatant was aspirated and placed in a clean 1.5 mL microcentrifuge tube. A BCA assay (Pierce) was performed to determine the protein concentration for each PK sample. Cleared lysate containing 25 ug of protein material for each PK sample were placed into separate wells of a 1.1 mL 96 well plate and HPLC water was added to bring the volume of the sample to 25 μL for each sample for final concentration of 1 ug/uL.

### ELISA

Miniprotein concentrations in mouse plasma were determined by an ELISA-like assay, in which the primary antibody of the indirect ELISA is substituted with a biotinylated antigen known to bind the target miniprotein. Plasma samples from pharmacokinetic experiments were adsorbed directly onto high-binding 96-well plates and incubated to allow passive adsorption. Standards were prepared by spiking known amounts of purified TNFR1-binding miniprotein into naïve mouse plasma, providing a matrix-matched calibration series run in parallel on each plate. Wells were washed and blocked, after which captured miniprotein was detected by incubation with biotinylated recombinant TNFR1. Following additional washes, plates were incubated with streptavidin-HRP (ThermoScientific. Cat: 21140) and developed with chromogenic substrate (UltraTMB. ThermoScientific Cat: 34028) with absorbance readout on a Spectramax i3 plate reader. Miniprotein concentrations in unknown samples were interpolated from a standard curve fit to the signal from the spiked standards.

## Results & Discussion

We set out with a goal of developing a quantitative proteomic assay that would enable rapid screening and high sensitivity detection of miniproteins in tissue, plasma, or whole blood samples. As our model we used a miniprotein binder targeting TNFR1 which was optimized for stability and bioavailability ^34^. Our assay selection was based on recent findings demonstrating that unit resolution PRM assays can achieve similar technical precision to high-resolution mass analyzers and have better lower limits of quantitation for most peptide analytes^28^. Therefore, we focused the current work on ion trap-based targeted quantification.

To enable absolute quantification of miniproteins in samples, we adapted internal standard-based targeted methods to use non-isobaric TMTpro rather than isotopically-labeled amino acids^35,36,37^(**Figure 1A**). Non-isobaric TMT and TMTpro variants have either no ^13^C or ^15^N in the reporter ions (TMTpro-zero) or reporter ion carbons and nitrogens almost fully labeled with ^13^C or ^15^N (TMTpro-super heavy, shTMTpro). These reagents are chromatographically indistinguishable from TMT and TMTpro reagents, and, thus, enable precursor quantification in proteomics assays analogous to stable isotope labeling (**Figure 1B**)^38,39^. Based on non-isotopic labeling with TMTpro, we used TMTpro-zero to label the internal standard peptides derived from our TNFR1 miniprotein (**Figure 1A,B**). Compared to TMTpro-labeled peptides in each sample, our internal standard peptides labeled with TMTpro-zero differ by a mass of 9.0175 Da (**Figure 1A**).

**Figure 1.**
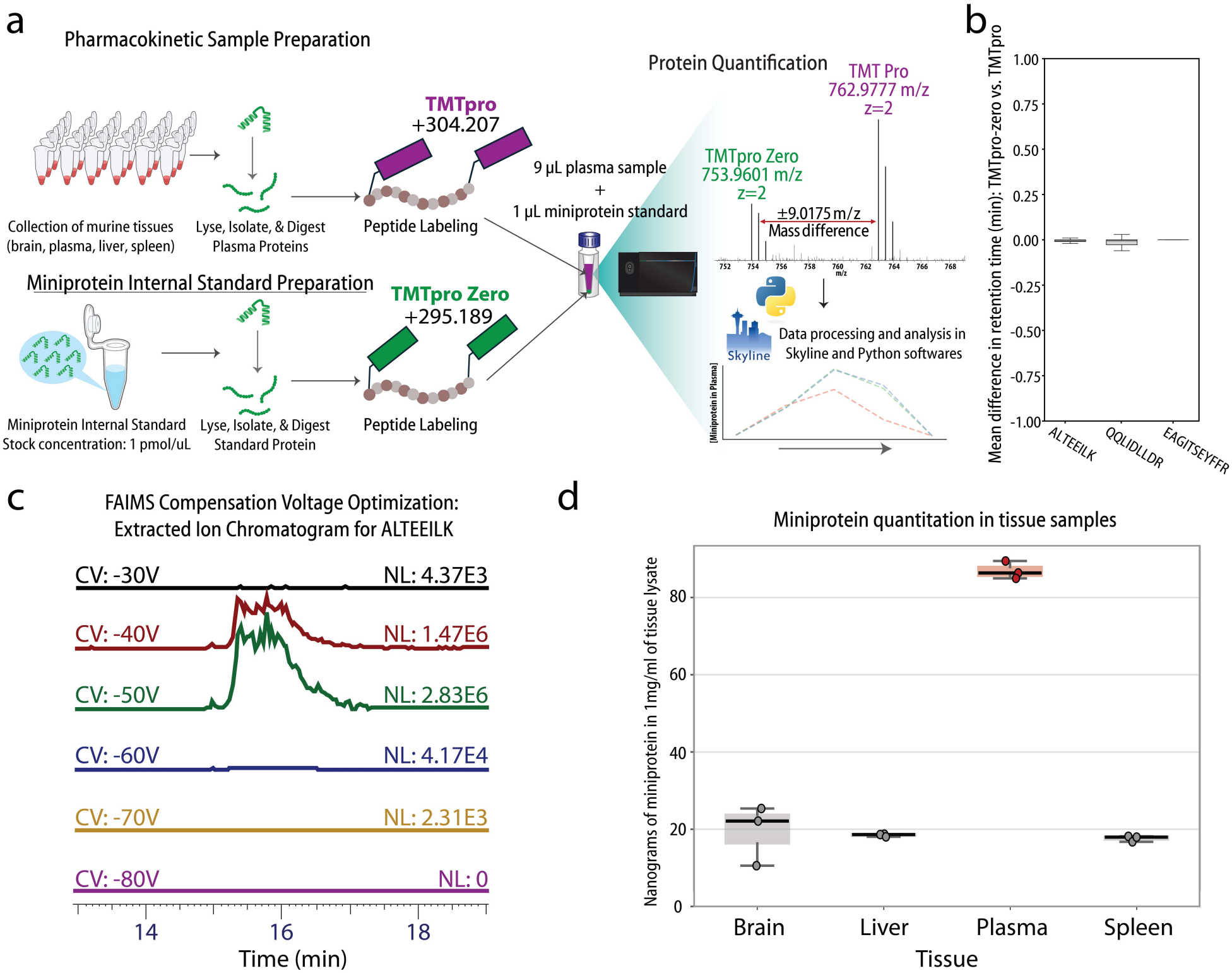
Design and optimization of an IS-PRM assay for computationally-designed proteins. (a) Workflow for the measurement of miniproteins in complex biological matrices. Proteins were isolated from biological samples, denatured, reduced, digested, and labeled with TMTpro reagents. Internal standard peptides derived from purified miniproteins were labeled with TMTpro-zero reagents. Combined biological and internal standard samples were analyzed using PRMs and Skyline. (b) Measurement of retention times for the internal standard (TMTpro-zero) and sample-derived miniprotein peptides. (c) FAIMS optimization of a TMTpro-labelled proteotypic peptide (ALTEEILK). Normalized intensity (NL) shown for each FAIMS CV applied. All traces are pulled from a single run. (d) Measured nanograms of miniproteins in murine biological samples (whole brain, liver, spleen, and plasma) per 1mg/ml of total protein lysate.

With miniprotein internal standard peptides labeled for quantification we wanted to ensure that we could maximize detection sensitivity of labeled miniprotein peptides. Proteomics analyses in whole blood or plasma are notoriously difficult owing to a large protein abundance dynamic range^40–42^. We and others have shown that high-field asymmetric-waveform ion mobility spectrometry (FAIMS) can enhance signal intensity and precursor selectivity for label-free and isobaric-tag-based peptide quantification^29,43^. Based on these findings, we performed a compensation voltage (CV) sweep (varying CV from −35 to −85 V in increments of 5 V) to determine if FAIMS would improve detection of IS-PRM peptides and identify the optimal CV to maximize the detection of miniprotein peptides (**Figure 1C**). Our CV sweep analysis identified three peptides that behaved well in our assay (ALTEEILK, QQLIDLLDR, EAGITSEYFFR). Notably, these peptides could all be robustly detected in our assays and none of the three are observed in either the native human or mouse proteomes (UniProtKB/Swiss-Prot, 12/2025) (**Figure 1B**). We used all three of these peptides for the analyses presented here.

Based on replicate injections of 100 fmol of labeled miniprotein peptides, application of FAIMS with a CV of −60 V maximized the measured intensity of the peptides targeted relative to no FAIMS (**Figure 1C, S1, S2**). Skyline traces from back-to-back injections of miniprotein peptides showed increased intensity when using FAIMS and a greater number of transition ions with the application of FAIMS at CV −60 V compared to no FAIMS application (**Figure S2A**,**B**). Across a dilution curve ranging from 500 amol to 500 fmol of miniprotein peptides, FAIMS enabled a 3.57-fold median increase in detected intensity with linear responses continuing to the lowest tested input of 500 amol (**Figure 1D, S2B**). FAIMS increased sensitivity throughout the dilution curve across a 3-orders of magnitude dilution curve (**Figure S3A**).

With our assay in place combining TMTpro labeling, IS-PRM, and FAIMS, we measured miniprotein abundance in murine plasma as well as across four tissues after treatment. Treatment was performed using intravenous tail vein injections. In addition to plasma, we measured miniprotein abundance in the brain, spleen, and liver of mice as other potential reservoirs for miniproteins^44^. As expected, after normalizing total protein concentration, the highest abundance of miniprotein was observed in the plasma of treated mice (**Figure 1D**), and minimal levels of miniprotein in murine spleen, liver, and brain tissue most likely due to the route of intravenous tail vein injection (**Figure 1D**).

Based on the success of quantifying miniprotein in multiple tissues, we moved on to measure the pharmacokinetics of miniproteins in murine plasma. Plasma was chosen as it is a matrix that is easy to collect and extensible to clinical sample collection. We used our TMTpro IS-PRM assay to monitor miniprotein abundance at five timepoints over 96 hours post intravenous treatment (**Figure 2A**). Mice were injected with 210 mg/kg of miniprotein and we measured the abundance of 3 proteotypic miniprotein peptides in two technical replicates for each of three biological replicates (**Figure S4, S5**). As before, internal standard peptides analyzed by IS-PRM at 100 fmol per LC-MS/MS injection were tagged with TMTpro-zero and proteins isolated from the mouse plasma samples were labeled with TMTpro.

**Figure 2.**
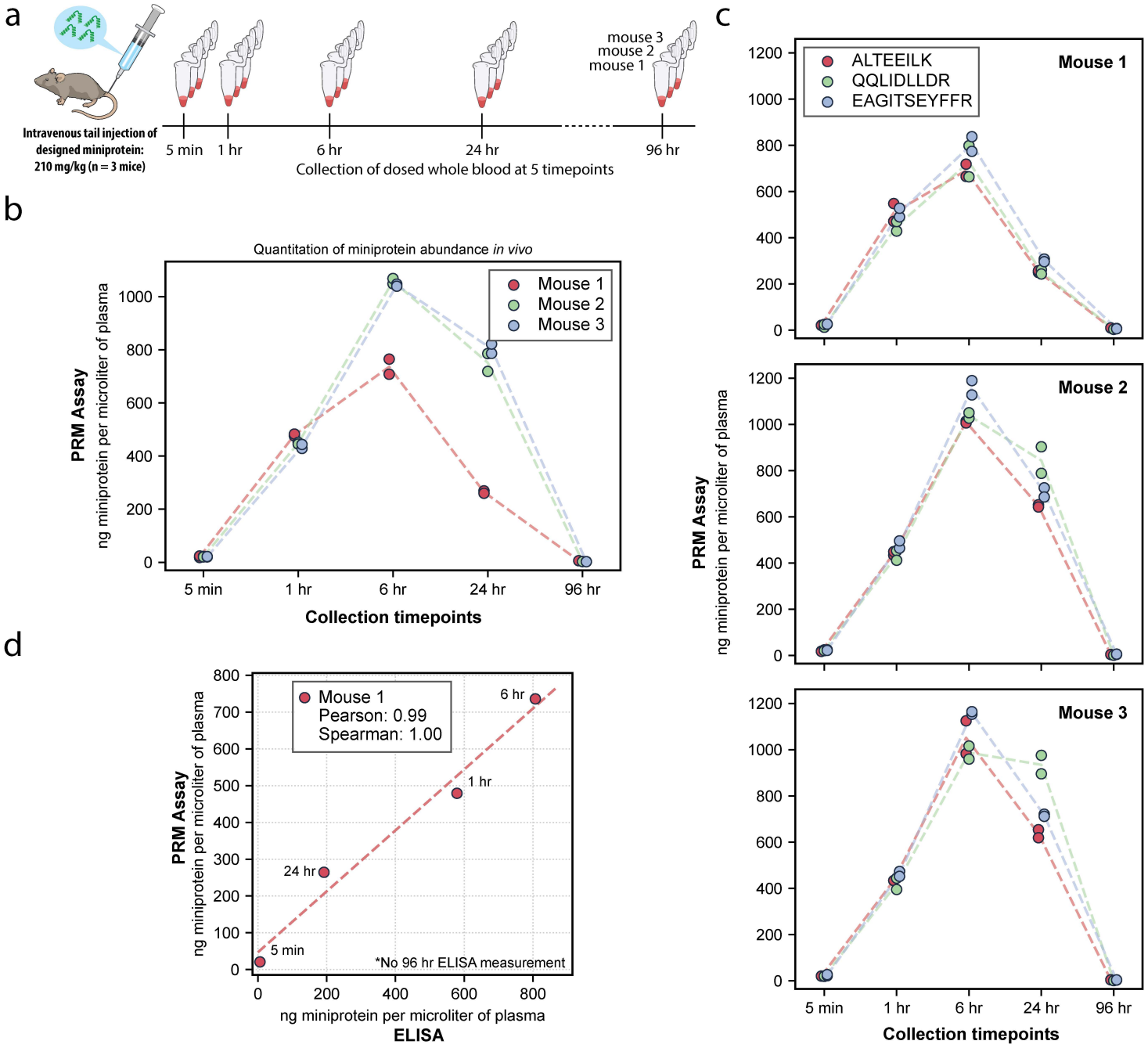
Pharmacokinetic measurement of miniprotein abundance in murine plasma. (a) Workflow for pharmacokinetic measurement of miniproteins at 5 timepoints across 96 hours. Mice were intravenously injected with 210 mg/kg of miniprotein. (b) Miniprotein was quantified by parallel reaction monitoring against TMT0-labeled synthetic standards of three tryptic peptides (ALTEEILK, QQLIDLLDR, EAGITSEYFFR) spiked at 100 fmol per injection, with endogenous peptides carrying the TMT126 channel. Peptide areas were averaged within each channel before ratioing; TMTpro0:TMTpro ratios. Points are individual injections (two technical replicates per animal per timepoint); dashed lines connect the per-animal geometric means at each collection timepoint. (c) Miniprotein peptide-resolved quantification for the data in panel b. (d) Comparison of normalized abundance of ELISA and PRM assays for each mouse. Both assays were carried out on the same originating plasma sample. The miniprotein was not detected by ELISA at the 96 hour timepoint.

Plasma sample collection began 5 minutes after injection of mice with miniprotein, and miniprotein-derived peptides were successfully detected by IS-PRM in all three mice at the earliest timepoints (**Figure 2B, S4**). For all three mice tested here, miniprotein abundance increased up to 6 hours post-injection, and decreased from 6 hours to 96 hours post-injection consistent with animals clearing miniprotein from their systems (**Figure 2B**). We observed concordant profiles for all three miniprotein peptides measured in the assay (**Figure 2C**). Miniprotein abundance measurements were consistent for quantification of all three proteotypic miniprotein peptides (**Figure S4, S5**). Furthermore, we validated the miniprotein abundance build up and clearance through matched measurements using both ELISA and our IS-PRM method in the same mice across treatment time (**Figure 2D, S5**). ELISA and IS-PRM assays generated consistent measurements of miniprotein abundances and confirmed maximal plasma abundance of the miniprotein at 6 hours after treatment (**Figure 2D**). Notably, we detected miniprotein 96 hours after treatment using the PRM assay though we were unable to quantify miniprotein using an ELISA at this timepoint (**Figure 2D, S4**).

## Conclusions

We establish IS-PRM using TMTpro and miniprotein internal standards as a viable method for pharmacokinetics of computationally-designed proteins. We demonstrate quantification of as little as 500 amol of miniprotein and the feasibility of IS-PRM for robust quantification and sensitivity across a 96 hour treatment course in mice.

## Acknowledgements

We would like to thank the members of the Schweppe lab and AI Proteins for providing technical advice and reviewing draft manuscripts. We would like to thank the MacCoss lab at the University of Washington for technical advice. We would like to acknowledge the following sources of support: Sponsored Research Agreement with AI Proteins (DKS), R35GM150919 (DKS), an Andy Hill CARE Distinguished Researcher Award (DKS), a Cancer Consortium New Investigator Award through the NIH/NCI Cancer Center Support Grant P30 CA015704 (DKS), the Pew Charitable Trusts (DKS), Chung-Ho Chen Cancer Research Fund (DKS), and T32 HG000035 predoctoral fellowship (to CDM).

## Conflicts of Interest

D.K.S. is a collaborator with Thermo Fisher Scientific and Genentech. X.M., A.V., M.I., J.B., J.P., E.C., and C.D.B. are employees of AI Proteins. The remaining authors have no conflicts to declare.

## Supplementary Information

**Supplementary Figure 1** Production and purification of the miniprotein. **Supplementary Figure 2** Application of FAIMS increases miniprotein detection sensitivity at −60V. **Supplementary Figure 3** FAIMS improves the detection sensitivity of the PRM assays for miniprotein peptides. **Supplementary Figure 4** Retention time apex of proteotypic miniprotein peptides for the murine treatment experiment. **Supplementary Figure 5** Per peptide pharmacokinetic measurement of miniprotein abundance in murine plasma. **Supplementary Figure 6** Comparison of normalized abundance of ELISA and PRM assays for each mouse per miniprotein peptide.

## Notes

### Competing Interest Statement

D.K.S. is a collaborator with Thermo Fisher Scientific, AI Proteins, and Genentech. X.M., A.V.R., D.J.E, M.E.I., J.W.B., J.A.P., E.C.N., and C.D.B. are employees of AI Proteins. The remaining authors have no conflicts to declare.

