## Supplementary Information for "Targeted proteomics and chemical barcoding enable *in vivo* pharmacokinetic measurement of designed miniproteins"

* Correspondence: chris.bahl@aiproteins.com, dkschwep@uw.edu

### Supplementary Information

**Supplementary Figure 1** Production and purification of the miniprotein.

**Supplementary Figure 2** Application of FAIMS increases miniprotein detection sensitivity at -60V.

**Supplementary Figure 3** FAIMS improves the detection sensitivity of the PRM assays for miniprotein peptides.

**Supplementary Figure 4** Retention time apex of proteotypic miniprotein peptides for the murine treatment experiment.

**Supplementary Figure 5** Per peptide pharmacokinetic measurement of miniprotein abundance in murine plasma.

**Supplementary Figure 6** Comparison of normalized abundance of ELISA and PRM assays for each mouse per miniprotein peptide.

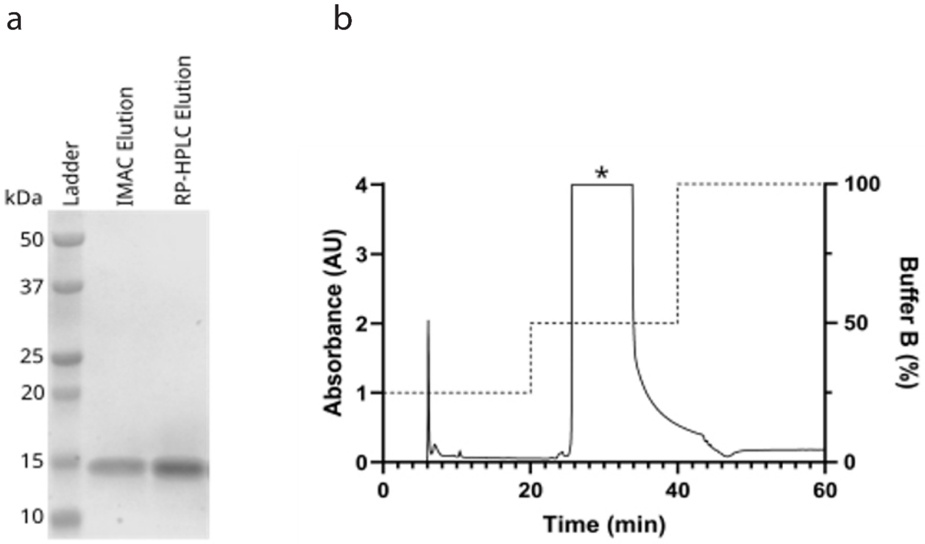


**Supplementary Figure 1** Production and purification of the miniprotein. (a) SDS-PAGE analysis of the purification steps. The sample after IMAC (protease elution) shows high purity, and the miniprotein remains intact after reverse-phase HPLC and after reconstitution of the lyophilized material in 50 mM phosphate, 137 mM NaCl, pH 7.4. (b) RP-HPLC chromatogram of the IMAC eluate on a Shim-pack GIST C18 column (5 µm, 10 × 250 mm) using a step gradient of 25%, 50%, and 100% buffer B (acetonitrile with 0.1% TFA) for 20 min each. The miniprotein (star) eluted during the 50% B step. Absorbance was monitored at 230 nm.

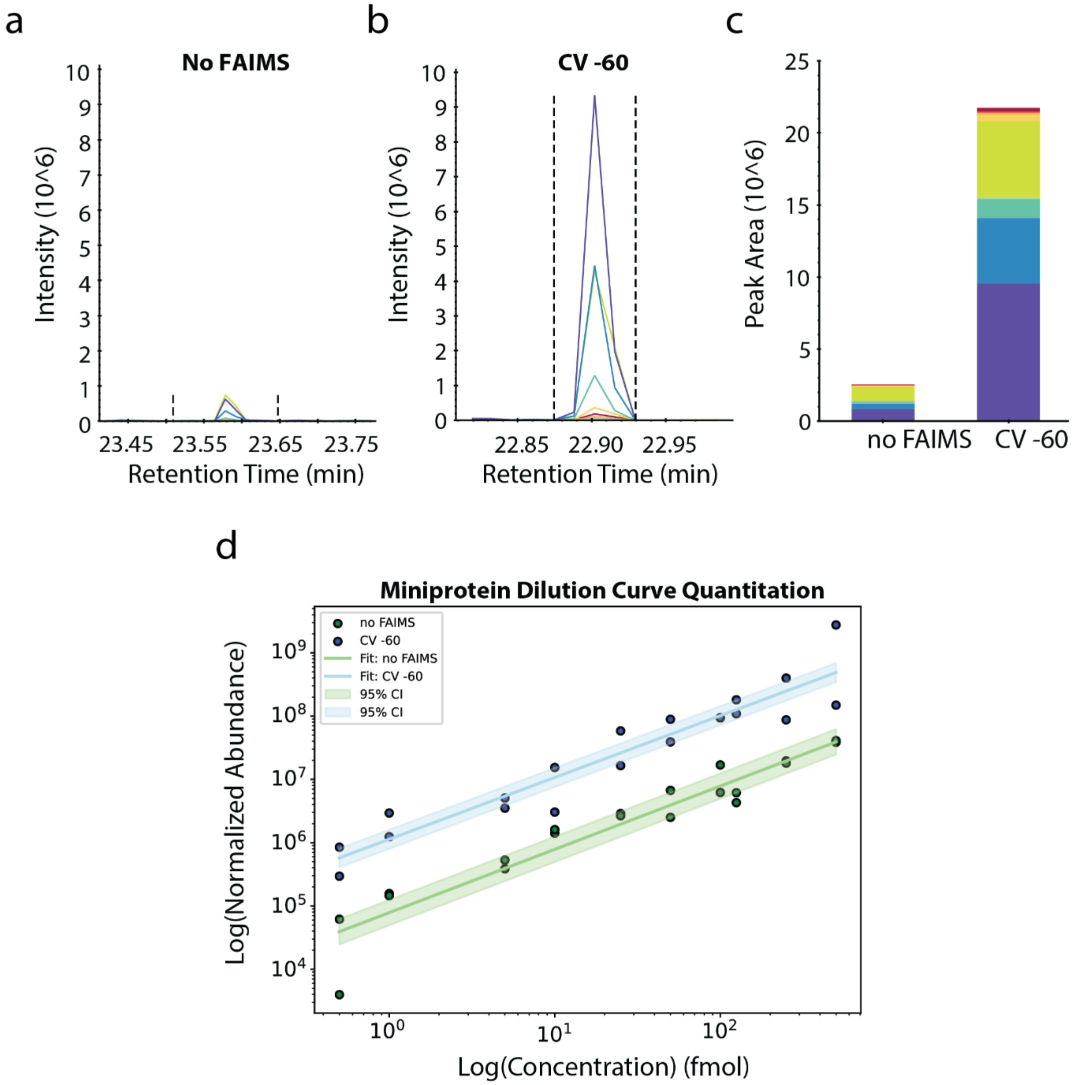



**Supplementary Figure 2** Application of FAIMS increases miniprotein detection sensitivity at -60V. (a-b) Comparing signal for replicate injections of miniprotein without FAIMS (a) or with FAIMS on and using a compensation voltage (CV) of -60V. Measurements for the ALTEEILK proteotypic peptide. (c) Quantification of peak areas for precursors and fragments from Skyline based on (a-b). (d) Quantification of miniprotein (ALTEEILK) across a dilution curve from 500 amol to 500 fmol.

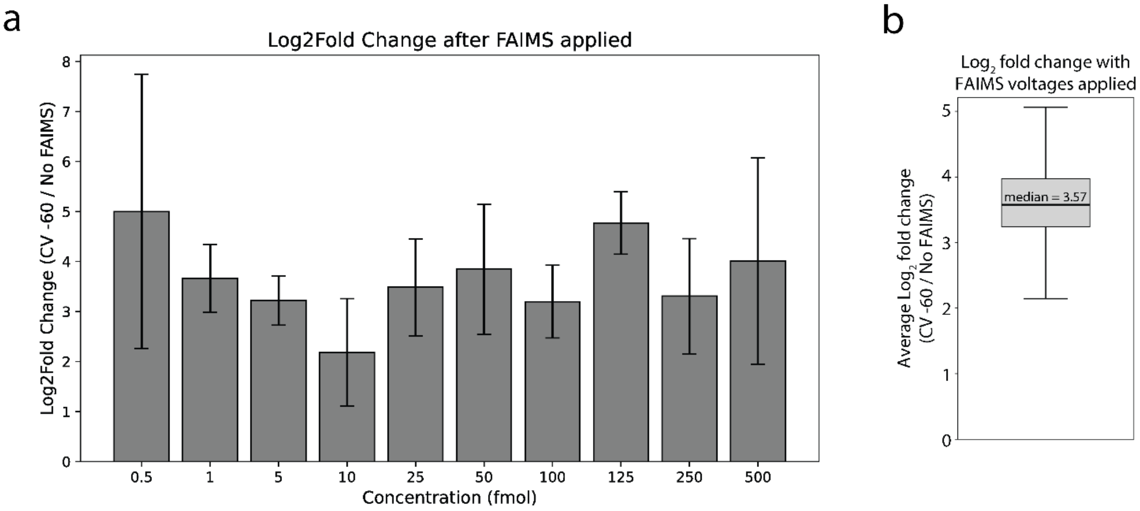


**Supplementary Figure 3** FAIMS improves the detection sensitivity of the PRM assays for miniprotein peptides. (a) Dilution curve from 500amol to 500 fmol of miniprotein using no FAIMS or FAIMS with a CV of -60V. Error bars represent standard deviations for replicate measurements. (b) Boxplot of the data from (a) showing a median fold improvement of FAIMS versus no FAIMS of 3.57-fold increase with FAIMS.

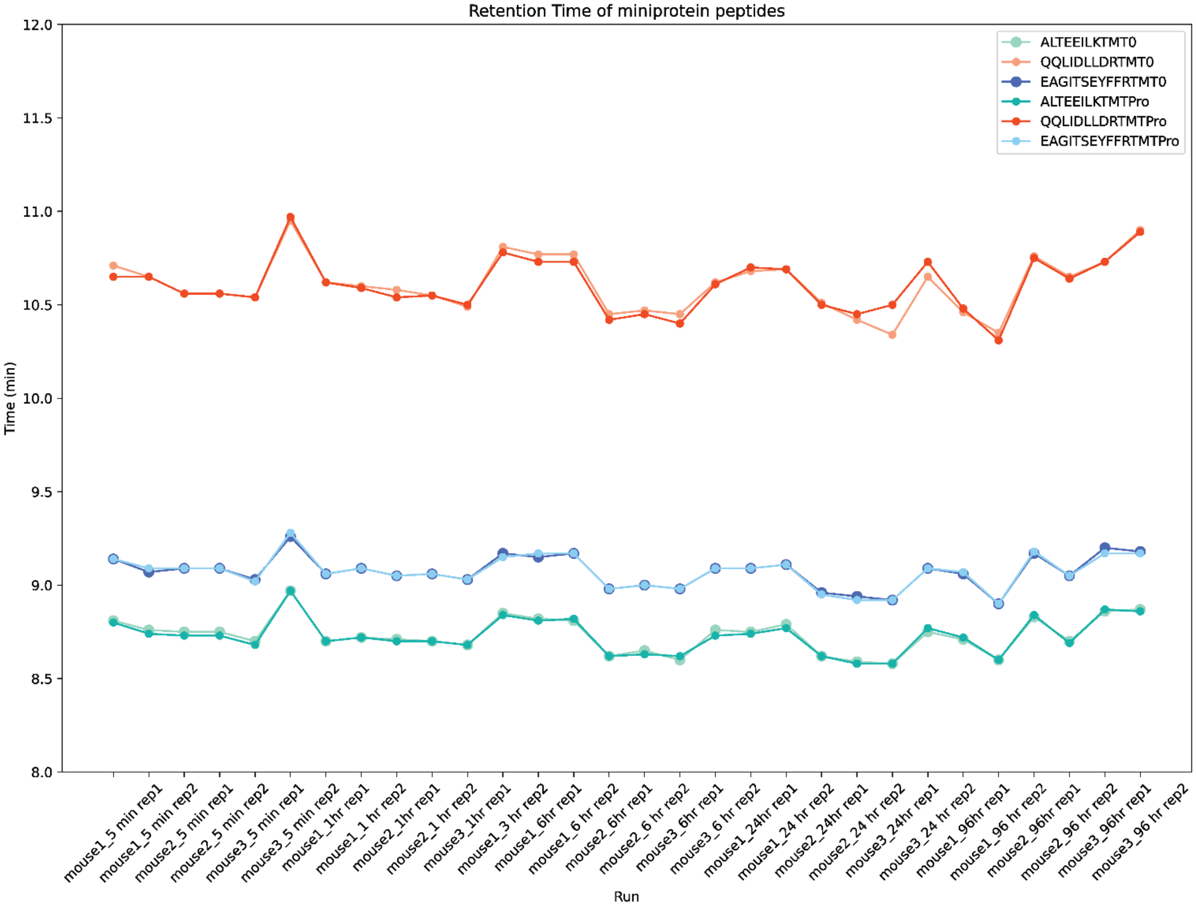


**Supplementary Figure 4** Retention time apex of proteotypic miniprotein peptides for the murine treatment experiment. Retention times for individual peptides throughout the experiment and the TMTpro and TMTpro-zero peptide elutions were consistent.

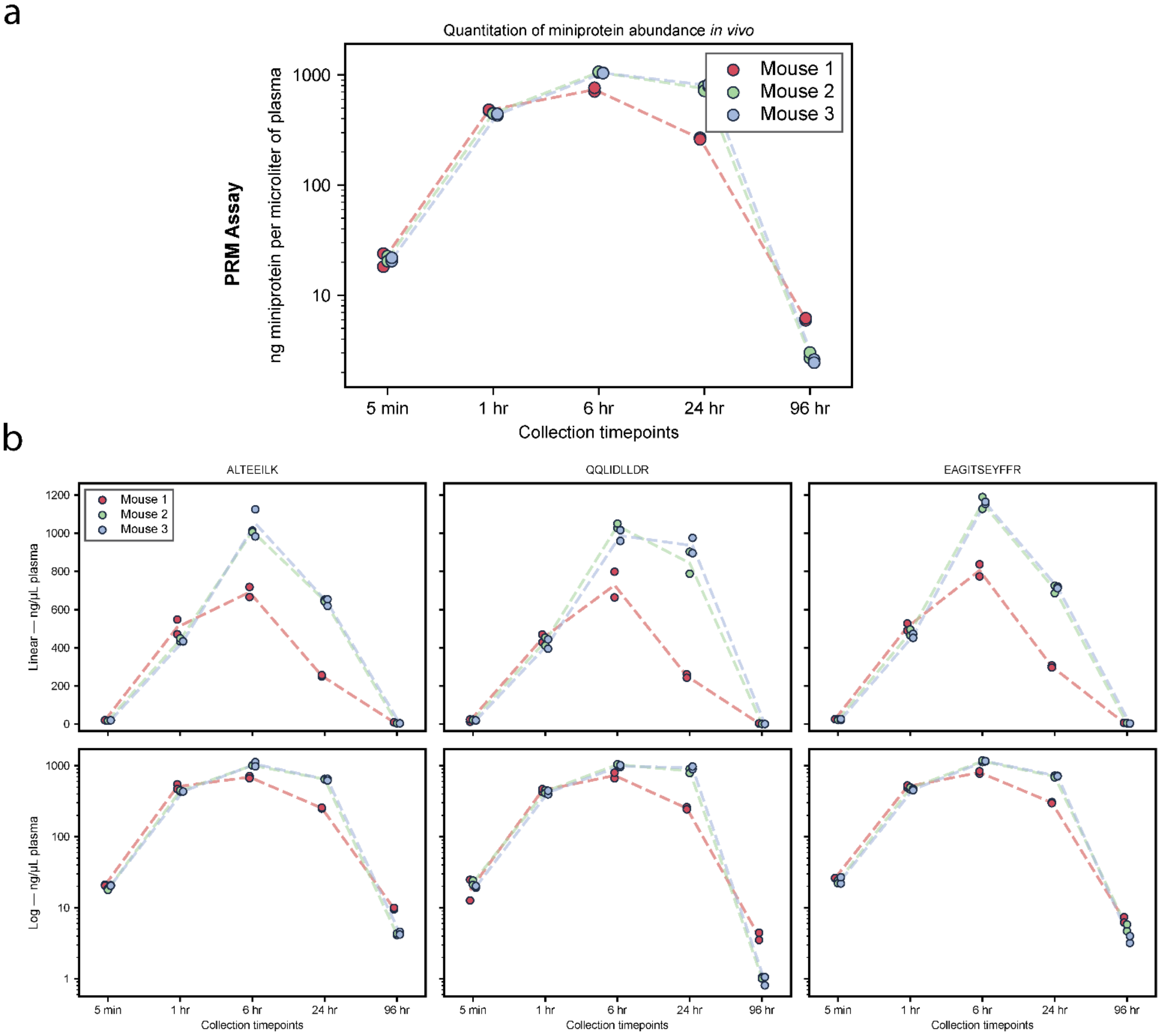


**Supplementary Figure 5** Per peptide pharmacokinetic measurement of miniprotein abundance in murine plasma. (a) Log-scale plot of miniprotein quantified by parallel reaction monitoring against TMT0-labeled synthetic standards of three tryptic peptides (ALTEEILK, QQLIDLLDR, EAGITSEYFFR) spiked at 100 fmol per injection, with endogenous peptides carrying the TMT126 channel. Peptide areas were averaged within each channel before ratioing; TMTpro0:TMTpro ratios. Points are individual injections (two technical replicates per animal per timepoint); dashed lines connect the per-animal geometric means at each collection timepoint. (b) Per peptide plot of the data in a.

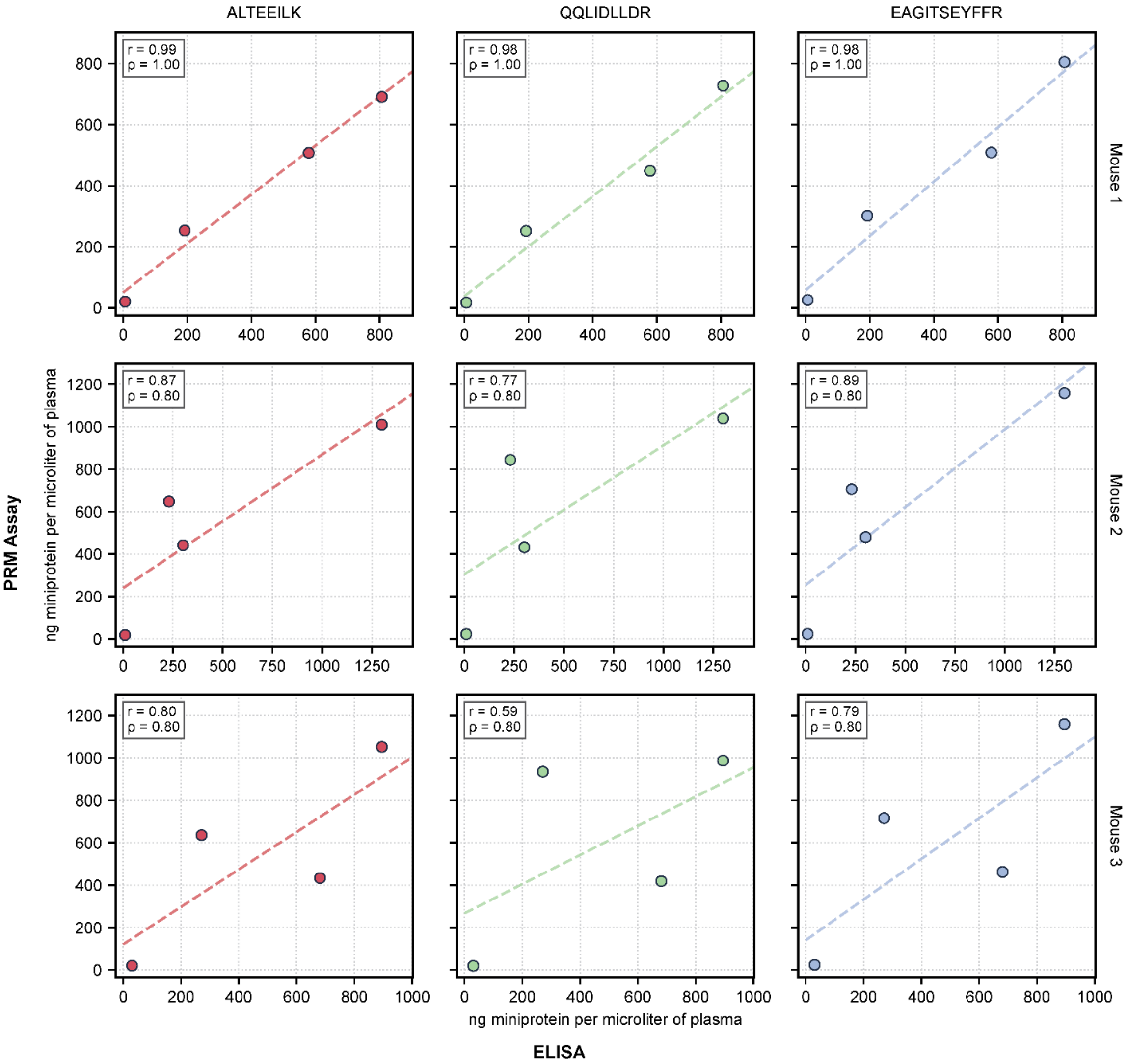


**Supplementary Figure 6** Comparison of normalized abundance of ELISA and PRM assays for each mouse per miniprotein peptide. Both assays were carried out on the same originating plasma sample. The miniprotein was not detected by ELISA at the 96 hour timepoint.
